# Decoupling optical sectioning from spot detection for quantitative 3D smFISH

**DOI:** 10.64898/2026.12.21.775952

**Authors:** Hiroaki Ohishi, Yuma Ito, Satoru Higashi, Hisato Kobayashi

## Abstract

Counting RNA molecules by single-molecule FISH (smFISH) underlies studies of single-cell gene expression, yet widefield pipelines rely on annotated training images, per-experiment thresholds and background removal whose effect on spot intensities is untested. Here we separate background removal from spot detection and quantification. darksecGPU, a GPU implementation of Dark sectioning, clears 3D stacks in 4.3 s, and its linear setting reduces the brightness-dependent bias of the original formulation (median ratio to raw 1.09 versus 2.72 for bright nuclear spots). autoSpot3D learns 3D detection from simulations of the microscope in use without manual labels, detects dim spots in widefield stacks equally well without and with background removal (94% and 93% recall at signal-to-noise ratio 4) and counts mRNAs in per-field single-molecule units. Finally, a locally deployed open-weight multimodal language model automated image assessment and threshold selection on a single workstation without transmitting data to external services.

---

Single-molecule fluorescence in situ hybridization (smFISH) resolves individual messenger RNA (mRNA) molecules as diffraction-limited spots, enabling direct transcript counting in single cells [1,2]. Probes against introns mark active transcription sites (TS) [3,4]; mRNA counts and nascent transcript levels at TS together underlie studies of transcriptional bursting [5–7], and sequential barcoding extends the readout to many genes [4,8]. Widefield microscopes remain the workhorse for these assays because they offer rapid volumetric acquisition and high photon collection efficiency. However, widefield three-dimensional (3D) stacks contain out-of-focus haze that varies across fields, axial depths and time points, complicating both the detection of dim single-molecule spots and the quantification of their intensities.

Conventional pipelines such as FISH-quant and its Python implementation big-fish, or RS-FISH, enhance spots with a Laplacian-of-Gaussian (LoG) filter [9] and call local maxima above a threshold [10–12]. Because the filter response scales with spot brightness and image noise, thresholds chosen manually or by elbow heuristics often do not transfer across experiments, channels or imaging sessions. Deep-learning detectors such as deepBlink [13] and Spotiflow [14] reduce this tuning, and SpotMAX [15] combines detection and quantification for multidimensional images, using automatic thresholding or a trained network. However, training typically requires annotated images, and labelling dim spots in 3D widefield stacks is slow and varies between observers [15]. It has also remained unclear whether such detectors need out-of-focus background to be removed first, or whether a network trained on realistic simulations of the microscope can detect single molecules directly in raw stacks.

Detections must then be converted into mRNA counts. A sensitive detector also captures dim background fluctuations, which standard workflows separate from true spots with a threshold chosen for each image or experiment [5,10,11]; bright accumulations of RNA such as TS are quantified against the single-molecule intensity [5,10,11]. A rule that expresses brightness in units of the single-molecule intensity of each field would remove the need for per-experiment thresholds. Even so, an analyst still decides by eye whether background removal is needed and whether a given threshold fits each image. These judgements rest on the analyst’s experience, a form of tacit knowledge [16] that is difficult to document and to transfer between laboratories. Large language models (LLMs) have been linked to bioimage tools so that analyses can be run by conversation [17–20], but these judgements remain with the user.

Removing out-of-focus haze remains useful for visual inspection, quality control and live-cell movies. Commercial platforms provide proprietary algorithms such as Leica Instant Computational Clearing (ICC) [21], restricted to vendor hardware. Dark sectioning [22] introduced an open, single-image algorithm based on frequency separation and the dark-channel prior [23] that needs neither a measured point-spread function (PSF) nor training data. It has since been used to remove out-of-focus background from the nuclear-stain channel before cell segmentation in multiplexed error-robust FISH (MERFISH) imaging [24]. However, its published implementations run on the central processing unit (CPU), and background removal can change the relative intensities of dim and bright spots, whereas photometry requires intensities proportional to those in raw images.

Here we asked what background removal contributes to quantitative widefield 3D smFISH, separately for intensity measurement and for spot detection. We developed darksecGPU, which runs Dark sectioning on a graphics processing unit (GPU) and adds a linear setting that keeps spot intensities nearly proportional to those in raw images. We developed autoSpot3D, a detector that learns from simulations of the microscope in use, with and without out-of-focus haze, and requires no annotated images; with it, we tested whether single molecules can be detected and counted directly in raw stacks, in units of single-molecule brightness. We then applied the procedure to public data sets from other microscopes and tested whether the judgements that remain for the analyst can be delegated to a local LLM.

## Results

### darksecGPU removes out-of-focus background in seconds and its linear setting preserves brightness ratios

To make Dark sectioning [22] practical for large 3D stacks and time series, we implemented it on a GPU (darksecGPU). We acquired two independent smFISH data sets (Experiments 1 and 2) in mouse embryonic stem cells on a widefield microscope, labelling *Nanog* exons with Alexa Fluor 488 (A488) and *Nanog* introns with ATTO 565 (A565; Methods). In maximum-intensity projections of raw stacks, single mRNA spots obscured by out-of-focus haze became visible after processing (Fig. 1a). On a single consumer GPU, clearing a 2,304 × 2,304 × 26-voxel stack took 4.3 s, 30 times faster than a NumPy implementation of the original algorithm on one CPU thread (130 s) and 9 times faster than on 20 CPU processes (40 s); reading and processing a live-cell movie (16 time points × 2 channels × 11 planes) took 2.0 min, against 31.9 and 8.8 min (Fig. 1b and Supplementary Fig. S1d). The output agreed with that of the original code (Supplementary Fig. S1a,b).

**Figure 1.**
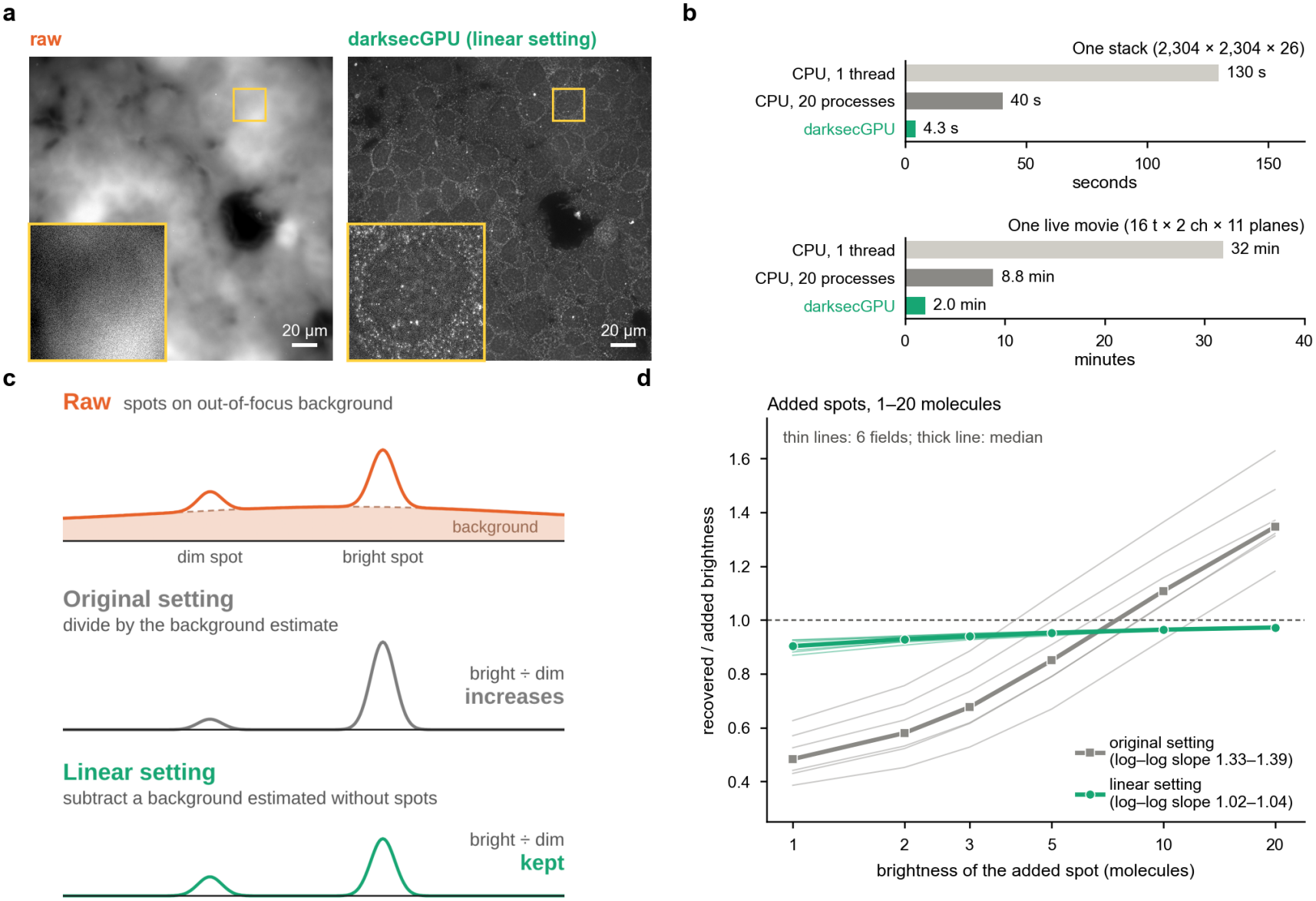
darksecGPU removes the out-of-focus background quickly, and the linear setting keeps brightness ratios. (a) The same field of a raw widefield smFISH stack and after darksecGPU (linear setting); maximum projections, insets show the boxed region, each image with its own display range. Scale bars, 20 µm. (b) Computation time for one stack and for one live movie, compared with a NumPy implementation of the original algorithm on the CPU (1 thread or 20 processes); the time for the movie includes reading and computation, not file writing. (c) Schematic of the two settings: the original setting divides by the background estimate, which increases the ratio of a bright to a dim spot; the linear setting subtracts a background that is estimated without the spots, which keeps the ratio. (d) Artificial spots of 1–20 molecules added to real raw images: recovered brightness divided by added brightness (thin lines, 6 fields; thick lines, median); the dashed line at 1 marks a spot recovered as added. With the original setting the ratio rose from 0.48 at one molecule to 1.35 at 20 molecules; with the linear setting it was 0.90 and 0.97.

For quantification, the original formulation has a drawback: it divides by the estimated background and estimates the background without excluding the spots, so that a dim spot loses a larger fraction of its signal than a bright one (Fig. 1c). We therefore added a linear setting that applies a morphological grey opening (21-pixel window) before the background is estimated, to keep diffraction-limited spots out of the estimate, and removes the background by subtraction rather than division (Methods). When artificial spots of 1–20 single-molecule equivalents were added to raw stacks of six fields, the recovered brightness relative to the added brightness rose from 0.48 at one molecule to 1.35 at 20 molecules with the original setting, but was 0.90 and 0.97 with the linear setting (log–log slopes 1.33–1.39 and 1.02–1.04; Fig. 1d). Examples of the same spots with the two settings are shown in Supplementary Fig. S1e–h.

### autoSpot3D detects spots in raw and in background-removed images with one model trained on simulations

To detect single-molecule spots without manual annotations, we trained autoSpot3D entirely on simulations of the microscope in use [25,26] (Fig. 2a). The shape of single-mRNA spots, the pixel noise and the background were measured on a few real fields, and simulated fields with spots at known positions were rendered both with out-of-focus haze (raw-like) and after its removal (darksecGPU-like), so that a single network can be used on either image (Fig. 2b; Methods). autoSpot3D is a 3D U-Net with squeeze-and-excitation blocks [27–29]; because axial sampling (400 nm) is coarser than lateral sampling (103.6 nm), pooling is restricted to xy, and each 1 × 4 × 4-voxel grid cell predicts the probability of containing a spot and its subvoxel offsets [13].

**Figure 2.**
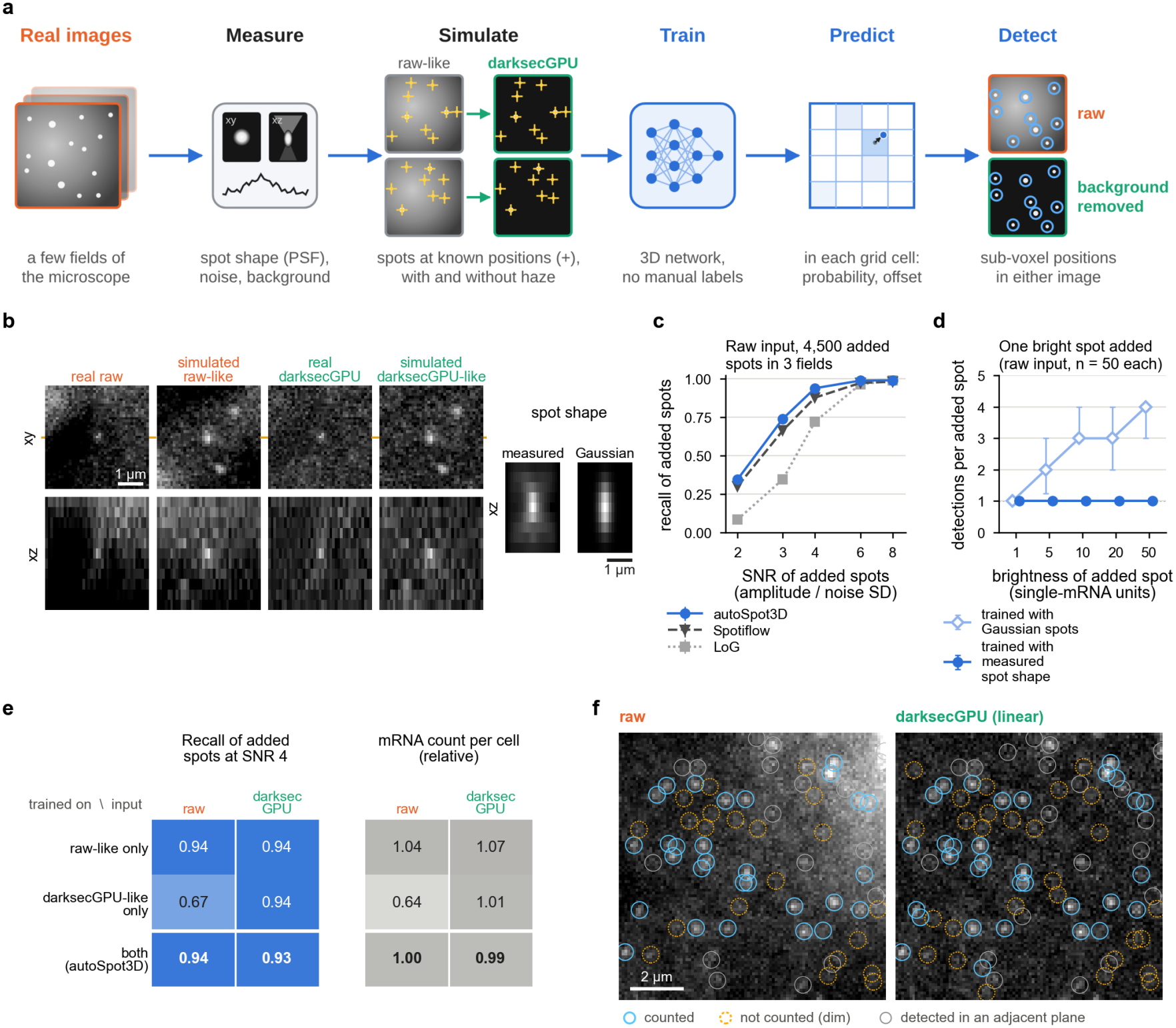
autoSpot3D detects spots in raw and in background-removed images with one model trained on simulations. (a) Training scheme. Spot shape, noise and background are measured on a few real fields; simulated images with and without out-of-focus haze carry spots at known positions and are used to train a 3D network without manual labels. (b) Real and simulated images as raw and after darksecGPU (linear setting), each centred on one single-mRNA spot (4 µm wide); xy and xz views, the xz view along the row marked by the ticks. The two real images and the two simulated images each show the same position. Grey scale, −2 to 9.5 noise s.d., the same range for all four images; xz at true aspect. Right, the spot shape in xz: the mean of isolated single-mRNA spots (measured) and a Gaussian of the width used for the model trained with Gaussian spots (square-root grey scale). Scale bars, 1 µm. (c) Recall of spots with the measured shape added to real raw stacks (4,500 spots, 3 fields), by signal-to-noise ratio (SNR; peak divided by the noise σ of the raw image), for autoSpot3D, for Spotiflow trained on the same simulations and for a Laplacian-of-Gaussian (LoG) detector with a threshold set automatically for each image. Error bars, 95% confidence intervals. (d) Number of detections within 1.0 µm of a single added spot of the measured shape, by its brightness in single-mRNA units, for autoSpot3D models trained with Gaussian spots or with the measured spot shape (medians and quartiles, 50 spots each). (e) Left, recall of added spots at SNR 4 for models trained on raw-like images only, on darksecGPU-like images only, or on both (autoSpot3D), tested on raw and darksecGPU inputs. Right, mean mRNA count per cell (2,970 cells) relative to the model trained on both with raw input. (f) The same region as a raw image and after darksecGPU (linear setting); maximum projection of 3 planes. Circles mark the detections of autoSpot3D on each image: within these planes (solid, counted; dotted, dimmer than the counting threshold) and in up to two planes above or below (grey). In this region, 29 detections are counted on the raw image, 32 on the darksecGPU image and 29 on both. Scale bar, 2 µm. All data, Experiment 1, except (d), for which one field of each experiment was used. In (c), the automatic LoG threshold gave 59–77 in the three fields shown; in 10 other fields of Experiment 1 it gave 292–333 and almost no detections (Methods).

We added spots with the measured shape to real raw stacks at defined signal-to-noise ratios (SNRs). At SNR 4, autoSpot3D recovered 94% of the added spots, compared with 88% for Spotiflow [14] trained on the same simulations and 72% for a LoG detector with a threshold set automatically for each image [11]; at SNR 6, the three detectors recovered 99%, 97% and 96% (4,500 spots in three fields; recall of autoSpot3D at SNR 4 in single fields, 0.92–0.95; Fig. 2c). Training with the measured spot shape mattered for bright spots: a model trained with Gaussian spots returned a median of three to four detections around a single added spot of 10–50 units, whereas the model trained with the measured shape returned one (Fig. 2d). Higher recall was not accompanied by more new detections without a counterpart: when spots were added at SNR 4, detections matching neither an added spot nor an earlier detection numbered 1.8 per 1,000 earlier detections for autoSpot3D and 9.8 for Spotiflow. Experiment 2 gave similar values (recall at SNR 4, 0.92 and 0.86).

We next asked whether detection benefits from prior background removal. A model trained only on raw-like images and the model trained on both image types recovered the same fraction of added spots at SNR 4 on raw input (0.94 and 0.94), and recall on darksecGPU input was nearly the same (0.94 and 0.93). In Experiment 2, it was 0.01–0.02 higher than on raw input. A model trained only on darksecGPU-like images recovered 0.67 on raw input and counted 0.64 times as many mRNAs per cell (Fig. 2e). In real images, the detections on raw and on darksecGPU images of the same region largely coincided (Fig. 2f). Thus, background removal was not required for spot detection when the detector had been trained on simulations that include haze.

### Counting mRNAs by brightness and reading bright spots

A sensitive detector also returns dim detections from background fluctuations. To count mRNAs without a threshold chosen for each experiment, we took the mode of the log-transformed integrated intensities of the cytoplasmic detections of each field as the single-molecule unit, and counted detections brighter than the mode minus 2 s.d. (Supplementary Fig. S2a; 87% of the cytoplasmic detections in the field shown). Each detection above the threshold contributed one count, irrespective of its brightness; the brightness of bright spots was reported in addition, in single-molecule units (below). Because the unit and the threshold are determined in each field, no value is carried over between experiments. The unit was consistent between fields (coefficient of variation 4.1% and 3.8% in Experiments 1 and 2), and the threshold lay on average at 0.46 units in both experiments. Counts per cell were nearly the same whether the spots had been detected on raw or on darksecGPU images (Spearman ρ = 0.997; ratio of means 0.99; 2,970 cells; Supplementary Fig. S2b).

Detections of two units or more (bright spots) were grouped by brightness (Supplementary Fig. S2c). Over the nucleus, the fraction of spots that coincided with a spot in the intron channel rose with brightness, from 0.02 below 2 units to 0.18 (2–3 units), 0.68 (3–5 units) and 0.93 (5 units or more), against at most 0.004 when positions were shifted; in the cytoplasm it was 0.03 or less below 5 units (Supplementary Fig. S2d). Bright nuclear spots are thus consistent with sites of nascent transcription, and their brightness gives the amount of RNA at the site in single-molecule units. Experiment 2 gave similar fractions (0.18, 0.76 and 0.95 for the three nuclear classes of 2 units or more).

Finally, we asked whether darksecGPU images can be used for this photometry. At the positions of the spots counted on raw images (9.9 × 10⁵ spots), brightness measured on images made with the original setting increased relative to raw with brightness (median ratio 1.11 at 0.9 units, 1.78 at 3.5 units and 3.3 at 11 units), whereas with the linear setting it stayed close to raw (1.01, 1.07 and 1.09; Supplementary Fig. S2e). For nuclear spots of 5 units or more, the median brightness relative to raw was 1.09 with the linear setting, 2.72 with the original setting and 1.07 on ICC images (Supplementary Fig. S2f). The linear setting of darksecGPU is therefore suitable both for visual inspection and for photometry.

### autoSpot3D applies to public data sets from other microscopes

To test whether the procedure can be used beyond our microscope, we applied it to two public data sets (Supplementary Fig. S3). For each data set, a model was built from the images themselves with autospot3d measure, simulation and training, without manual labels, and was applied without per-image tuning. In sequential RNA FISH images acquired on a spinning-disk confocal microscope [7,30], we compared the detections with the spots of the original analysis, in which a big-fish threshold had been chosen manually for each probe; in both, spots at least 20 times the noise σ above the local background were counted (Methods). Of the 8,118 spots of the original analysis, 4,136 in 27 images met this criterion; autoSpot3D detected 99% of them (precision 0.78), and the numbers of spots per image were correlated (Spearman ρ = 0.97; Supplementary Fig. S3a–c). In widefield smFISH images of *CTT1* and *STL1* in budding yeast [31], the mean number of mRNAs per cell was close to the values of the original authors, both before osmotic stress, when the two genes are barely expressed (0.01–0.51 versus 0.00–0.62 mRNAs per cell), and 10 min after stress (ratio to the authors’ values 0.81–1.56, median 0.98; Supplementary Fig. S3d,e). The largest and the smallest ratio both concerned *STL1*, in single fields of two experiments (Methods). For the yeast data, the radius for removing duplicate detections was set in physical length and the single-molecule unit was estimated from the 10-min fields of each experiment (Methods). Applying darksecGPU (linear setting, default parameters) to these images before detection gave similar counts (0.94–1.00 times the counts from unprocessed images for six sequential FISH images; 0.98–1.16 times for the eight yeast images at 10 min), and integrated intensities remained proportional (log–log slopes 0.98–1.04).

### A local large language model automates the judgements that remain after spot detection

To test whether the judgements that remain after spot detection can be automated, we arranged the analysis as six steps that mirror manual analysis (Fig. 3a): measuring the image, choosing raw or darksecGPU input, detecting spots with autoSpot3D, choosing an intensity threshold among three candidates computed from the distribution of integrated intensities (valley, mixture and elbow; Methods), calculating confirmation values, and counting the spots above the chosen threshold while flagging ambiguous images for manual review. In manual analysis, detection parameters are often selected by visual inspection of a few images [15]. The two judgements were delegated to an open-weight multimodal LLM running locally, so that no images leave the user’s computer: the LLM chooses the input from the type of microscope and the measured image properties, and the threshold from a figure and the accompanying statistics.

**Figure 3.**
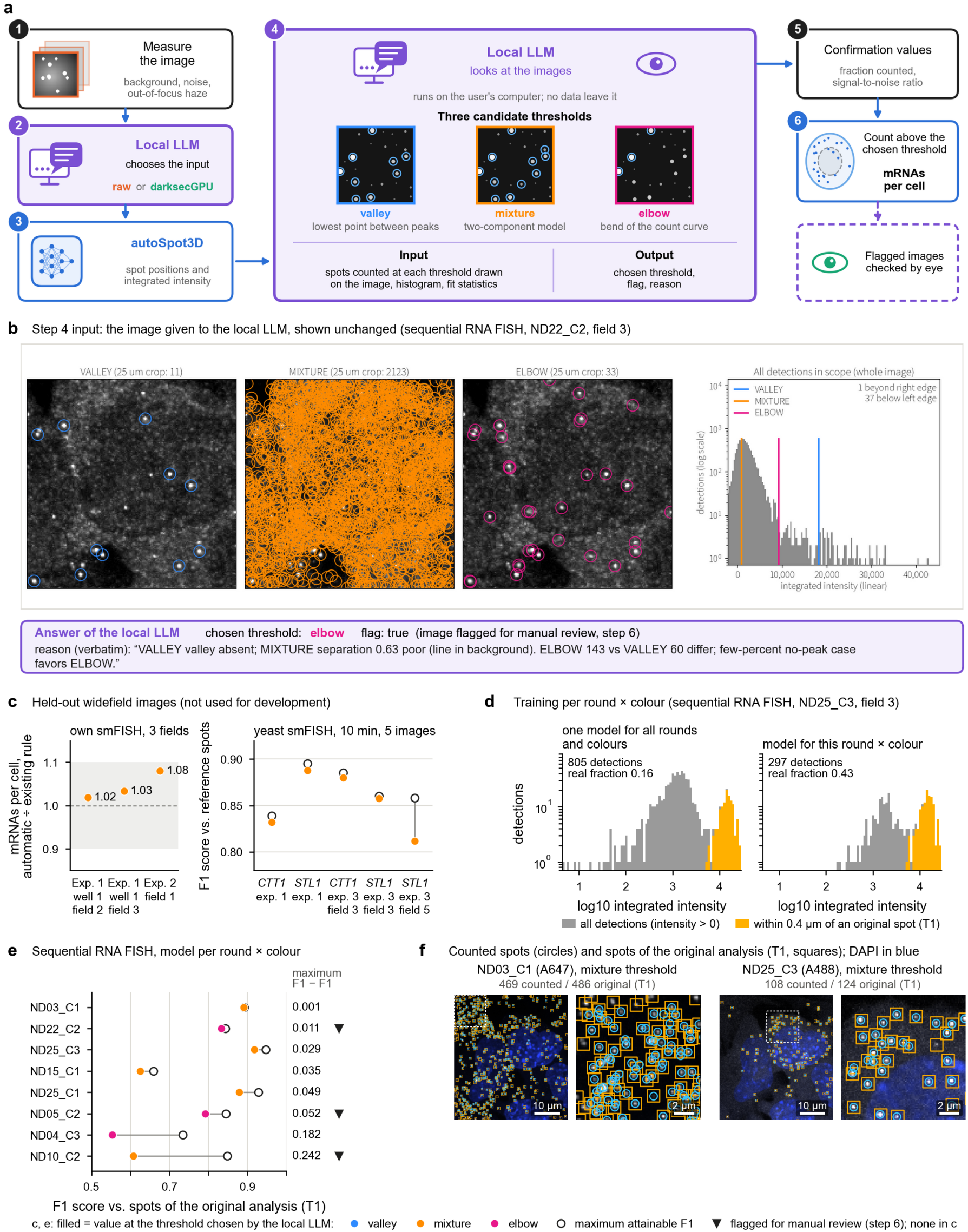
A local LLM makes the judgements that remain after spot detection. (a) The six steps. The image is measured; a local LLM chooses raw or darksecGPU input from the measured values; autoSpot3D detects the spots; the LLM chooses one of three candidate thresholds from a figure and the accompanying statistics; confirmation values are calculated; and the spots above the chosen threshold are counted. Flagged images are checked by eye. The small images in step 4 and the cell in step 6 are illustrations. (b) The figure given to the LLM for one sequential RNA FISH image (ND22_C2, field 3), shown unchanged, and its answer. The figure contains a 25-µm window of the maximum-intensity projection with the spots counted at each candidate threshold (circles) and the histogram of integrated intensities with the three thresholds. The reason is given verbatim. (c) Widefield images not used for development. Left, three fields of our smFISH data: mRNAs per cell at the chosen threshold divided by the number obtained with the counting rule of Supplementary Fig. S2; grey band, 0.9–1.1. Right, five yeast images 10 min after addition of NaCl: F1 score against the reference spots at the chosen threshold (filled; colour, chosen threshold) and maximum attainable F1 (open). (d) Integrated intensities of the detections in one sequential RNA FISH image (ND25_C3, field 3) with one model for all rounds and colours (left) and with a model trained for this round and colour (right). Grey, all detections with a positive integrated intensity; amber, detections within 0.4 µm of a spot of the original analysis (T1; Methods). Real fraction, fraction of detections within 0.4 µm of any spot of the original analysis. (e) Eight rounds and colours of sequential RNA FISH, each with its own model (field 3): F1 at the threshold chosen by the LLM (filled) and maximum attainable F1 (open), ordered by their difference (right). Triangles, images flagged for manual review. (f) Spots counted at the chosen threshold (circles) and spots of the original analysis (squares) in two images of e; RNA in white and DAPI in blue (maximum-intensity projections). Right of each image, enlargement of the dashed square. Scale bars, 10 µm (whole images) and 2 µm (enlargements). The maximum attainable F1 is the highest F1 over all thresholds (Methods). For the sequential FISH images, recall refers to the spots marked T1 and precision to all spots of the original analysis, without one-to-one matching (Methods).

To choose the threshold, the LLM receives the views an analyst inspects, namely maximum-intensity projections overlaid with the spots counted at each candidate threshold and the intensity histogram, together with the counts and fit statistics as text, and returns the chosen threshold, a flag for manual review and a brief reason (Fig. 3b). In the example shown, the mixture threshold fell within the background and no valley was present in the distribution; the LLM chose the elbow threshold (F1 score 0.833 against the spots of the original analysis; maximum attainable F1 0.843) and returned the same choice when the order of the candidates was reversed.

After fixing the prompt and the figure layout on six development images, we evaluated the procedure on widefield images not used for development (Fig. 3c); the LLM chose darksecGPU input for six of these eight images and raw input for two. In three fields of our smFISH data, mRNA counts per cell were 1.02–1.08 times those obtained with the counting rule of Supplementary Fig. S2. In five yeast images acquired 10 min after stress, F1 against the reference spots was 0.83–0.89 and within 0.01 of the maximum attainable F1 in four images, and 0.81 (maximum 0.86) in the fifth; no image was flagged.

In Supplementary Fig. S3, the sequential FISH images were analysed with one model for all rounds and colours and spots were counted above a fixed brightness criterion, because many dim detections were returned. As probes, fluorophores and background differ between rounds and colours, we trained a model for each round and colour from two fields and applied it to a third. For these images the input was fixed to raw, and the LLM chose only the threshold. In one example, compared with a single model trained on raw-like images for all rounds and colours, this increased the fraction of detections matching spots of the original analysis from 0.16 to 0.43 without reducing recall (0.99), and separated the intensity distribution into two populations (Fig. 3d). Across eight rounds and colours, F1 at the chosen threshold was within 0.05 of the maximum attainable F1 in five and 0.05–0.24 below it in three; three images were flagged for manual review, including the one with the largest difference (Fig. 3e,f). The mean F1 over the eight images was 0.76 at the thresholds chosen by the LLM, against 0.60, 0.58 and 0.47 when the valley, the mixture or the elbow threshold was used for all images, and 0.80 for the best of the three candidates in each image. In the more uniform yeast images, the valley threshold alone gave a similar mean F1 (0.86, against 0.85 for the LLM).

## Discussion

This study separated two questions about background removal in widefield 3D smFISH: whether spot detection requires it, and how it affects the intensities used for quantification. For detection it was not required: a network trained on simulations of the microscope that include out-of-focus haze detected single molecules in raw stacks as well as in cleared ones, whereas a network trained only on cleared images lost dim spots on raw input. For quantification, the original Dark sectioning formulation [22], introduced for visual contrast, increased the brightness of bright spots relative to dim ones; a linear setting restored a nearly proportional response, and the GPU implementation reduced the processing time to seconds. Generalist frameworks such as SpotMAX [15] cover the steps from spot detection to quantification in single cells; how background removal affects these steps is a separate question, which we addressed here.

Counting was separated from detection. Rather than suppressing dim detections with a high probability cutoff, which would lower recall, all detections are kept and the single-molecule unit and the counting threshold are read from the brightness distribution of each field; brightness in these units then identifies candidate sites of nascent transcription. Training with the measured spot shape rather than a Gaussian was needed for bright spots to be returned as single detections. With the same simulations, autoSpot3D recovered more dim spots than Spotiflow [14], possibly because pooling is restricted to xy and full axial resolution is preserved; we did not test which element accounts for the difference.

The last step of spot counting has remained a judgement made by eye. LLMs have so far entered this field mainly as an interface: in U-FISH [17] and in agents for bioimage analysis [18–20], the model translates a request into calls to tools or into code, and a fixed threshold or the user decides which spots are counted. For cell segmentation, GenCellAgent uses a vision–language model to score the masks and to trigger their refinement [32]. Here the procedure was fixed, an LLM was used only at the two points where an analyst makes a judgement, and its choices were compared with reference counts or reference spots, in widefield images not used for development and, as an exploratory analysis, in sequential FISH images (Fig. 3). The prompt explains how each candidate threshold is derived and when it is reliable, and gives general rules for choosing among them; applying these to a given image is left to the model, a step that otherwise rests on the analyst’s tacit knowledge. To our knowledge, an LLM has not previously been used to make these judgements. Whereas the earlier systems relied on proprietary models reached through a cloud service, the model used here is open-weight and runs on a workstation with a consumer GPU: the images do not leave the user’s computer, there are no charges per image, the weights can be archived with the analysis, and the model can be replaced as open-weight models improve.

Several points define the scope of this work. Our validation used *Nanog* smFISH in mouse embryonic stem cells on one microscope; the applications to public data sets and to sequential FISH were exploratory, and the spots of the original analyses are not ground truth. The LLM was evaluated on a small number of images, and in sequential FISH rounds with few real spots among the detections, F1 at the chosen threshold was 0.05–0.24 below the maximum attainable F1. Spots closer than the non-maximum suppression radius are merged, so dense nascent transcripts are quantified by brightness rather than by counting.

Together, darksecGPU and autoSpot3D separate the clearing of images for viewing from spot detection and photometry in widefield 3D smFISH, without manual annotation or per-experiment thresholds. With a local LLM whose choices and reasons can be inspected for the judgements that remain, these tools bring quantitative single-molecule imaging closer to a reproducible analysis that runs on a single workstation.

## Methods

### Samples

C57BL/6N-derived mouse embryonic stem cells (JM8A3.N1) [33] were maintained on dishes coated with gelatin (Sigma-Aldrich, G1890) at 37 °C and 5% CO₂ in a modified 2i/LIF medium containing a reduced concentration of the MEK inhibitor PD0325901 (0.4 µM instead of the standard 1 µM; hereafter low-PD 2i/LIF medium) [7,34,35]: KnockOut DMEM (Thermo Fisher Scientific, 10829018) supplemented with 15% fetal bovine serum (FBS; Cytiva, SH30396.03), 0.5 mM StemSure monothioglycerol (FUJIFILM Wako, 195-15791), 1× MEM non-essential amino acids (FUJIFILM Wako, 139-15651), 2 mM L-alanyl-L-glutamine (FUJIFILM Wako, 016-21841), 10 ng/ml recombinant mouse leukemia inhibitory factor (LIF; Qkine, QK018-0025), 20 µg/ml gentamicin sulfate (FUJIFILM Wako, 078-06061), 0.4 µM PD0325901 (ChemScene, CS-0062) and 3 µM CHIR99021 (Tokyo Chemical Industry, C2943). For microscopy, cells were grown as a monolayer on 8-well chambered coverglasses (#1.5 high-performance coverglass, 75 mm × 25 mm standard base; Cellvis, C8SB-1.5H) coated with 5 µg/ml Biolaminin 511 LN (BioLamina, BLA-LN511-0502).

For smFISH, medium was aspirated and cells were fixed with 4% paraformaldehyde in phosphate-buffered saline for 10 min at room temperature, then washed three times with 1× PBS. Cells were permeabilized with 70% ethanol for 1 h at 4 °C in the dark, air-dried for 10–15 min at room temperature after ethanol removal, and further permeabilized with 0.5% Triton X-100 (Thermo Fisher Scientific, A16046) in 1× PBS for 15 min at room temperature, followed by three washes with 1× PBS [7,34].

*Nanog* exon and intron transcripts were targeted with 24 primary probes each (Eurofins; sequences are available from the corresponding author upon reasonable request). Each primary probe carried a target-specific sequence flanked by two 16-nucleotide (nt) adaptor arms; each arm recruited a 73-nt bridge probe with three binding sites for a dye-labelled 16-nt readout probe. After rinsing with 2× saline-sodium citrate (SSC; prepared from 20× SSC, Nacalai Tesque, 32146-91), cells were incubated with primary probe pools (10 nM per probe) in 50% hybridization buffer—consisting of 50% formamide (FUJIFILM Wako, 066-02301), 2× SSC and 10% (w/v) sodium dextran sulfate (Nacalai Tesque, 03879-72)—in a humidified chamber at 37 °C for 24–72 h. Samples were then washed with 55% wash buffer (55% formamide, 2× SSC and 0.1% Triton X-100) for 30 min at room temperature, washed three times with 4× SSC, and kept in 4× SSC.

For readout hybridization, bridge probes and dye-labelled 16-nt readout probes were pre-mixed at a 1:2 ratio for 10 min at room temperature in the dark and diluted 500-fold in 10% ethylene carbonate (EC) buffer, consisting of 10% ethylene carbonate (Sigma-Aldrich, E26258), 10% (w/v) sodium dextran sulfate (Nacalai Tesque, 03879-72) and 4× SSC. Exon probes were read out with Alexa Fluor 488 (A488; bridge_320_to_A488 and readout_0106_A488) or Alexa Fluor 647 (A647; bridge_320_to_0067_A647 and readout_0067_A647) readouts, and intron probes with ATTO 565 (A565; bridge_240_to_A565 and readout_0100_A565) readouts. Cells were incubated with the readout mixture in 10% EC buffer for 20 min at room temperature, rinsed with 4× SSCT (4× SSC and 0.1% Triton X-100), washed with 12.5% wash buffer (12.5% formamide, 2× SSC and 0.1% Triton X-100) for 1 min at room temperature, rinsed again with 4× SSCT, and counterstained with 10 µg/ml DAPI (Nacalai Tesque, 11034-56) in 4× SSCT for 1 min. Immediately before imaging, the solution was replaced with anti-bleaching buffer consisting of 50 mM Tris-HCl pH 8.0 (Nacalai Tesque, 35435-11), 300 mM NaCl (Nacalai Tesque, 31334-51), 2× SSC, 3 mM Trolox (Sigma-Aldrich, 238813), 0.8% (w/v) D-glucose (Nacalai Tesque, 16805-35), 1,000-fold diluted catalase (Sigma-Aldrich, C3155) and 0.5 mg/ml glucose oxidase (Sigma-Aldrich, G2133) [7,34].

### Plasmid construction

To construct the piggyBac expression plasmid pPB-CAG-dCas9-HaloTag, three DNA fragments were amplified by polymerase chain reaction (PCR): the piggyBac vector backbone carrying the cytomegalovirus early enhancer/chicken β-actin (CAG) promoter (6.1 kbp, amplified from pPB[Exp]-CAG>EGFP, VectorBuilder VB010000-9812mat, with KOD Long PCR Master Mix, Toyobo, KML-101), the coding sequence of catalytically inactive *Streptococcus pyogenes* Cas9 (dCas9; 4.2 kbp, amplified from CRISPRoff-v2.1, Addgene 167981 with KOD Long PCR Master Mix) and the HaloTag coding fragment (0.9 kbp, amplified from EasyFusion Halo, Addgene 112850, with KOD One PCR Master Mix, Toyobo, KMM-101). Following gel or column purification (Zymoclean Gel DNA Recovery Kit, Zymo Research, D4002; and DNA Clean & Concentrator, Zymo Research), the dCas9 and HaloTag fragments were joined into a 5.1-kbp dCas9-HaloTag cassette (amplified with KOD FLEX PCR Master Mix, Toyobo, KMX-101) and assembled into the pPB-CAG backbone using NEBuilder HiFi DNA Assembly Master Mix (New England Biolabs, E2621) at 50 °C for 30 min. The assembled plasmid was propagated in NEB Stable Competent *E. coli* (New England Biolabs, C3040I), purified with the Monarch Spin Plasmid Miniprep Kit (New England Biolabs, T1110L) and verified by restriction digestion with PvuII-HF (New England Biolabs, R3151M) and sequencing.

### Establishment of the dCas9-HaloTag cell line

JM8A3.N1 mouse embryonic stem cells (2 × 10⁵ cells per well) were seeded on gelatin-coated 12-well plates (Thermo Fisher Scientific, 150628) in low-PD 2i/LIF medium and co-transfected with pPB-CAG-dCas9-HaloTag (200 ng), a piggyBac transposase expression vector (pRP[Exp]-CAG>PBase, 50 ng; VectorBuilder, VB010000-9785ead) and pPGKpuro (20 ng; Addgene, 11349) using Lipofectamine 3000 (Thermo Fisher Scientific, L3000001) in Opti-MEM I Reduced Serum Medium (Thermo Fisher Scientific, 31985062) according to the manufacturer’s instructions. From 1 day after transfection, cells were selected with puromycin (InvivoGen, 58-58-2) in low-PD 2i/LIF medium and subsequently replated at clonal density (1,000 cells per 6-cm dish). Eight days after transfection, 18 single colonies were picked and expanded. Expression of dCas9-HaloTag was verified by fluorescence microscopy after incubation with 20 nM JF646 HaloTag ligand (Promega, HT1060) for 30 min, and one verified clone was used for all live-imaging experiments.

### sgRNA delivery and live imaging

Chemically synthesized single guide RNA (sgRNA) targeting telomeric repeats (sgTelo; Integrated DNA Technologies) was introduced into dCas9-HaloTag mouse embryonic stem cells by electroporation. Briefly, cells suspended at 1 × 10⁷ cells/ml in Opti-MEM were mixed with 0.6 µM sgTelo and 1.2 µM Alt-R Cas9 Electroporation Enhancer / carrier DNA (Integrated DNA Technologies) in 2-mm-gap cuvettes (Nepa Gene, EC-002S) and electroporated using a NEPA21 electroporator (Nepa Gene; poring pulse: 150 V, 5 ms pulse length, 50 ms interval, 2 pulses, 10% decay rate, + polarity; transfer pulse: 20 V, 50 ms pulse length, 50 ms interval, 5 pulses, 40% decay rate, +/− polarity). Immediately after electroporation, cells were diluted in low-PD 2i/LIF medium and seeded into 8-well chambered coverglasses pre-coated with 5 µg/ml Biolaminin 511 LN for 1–2 h at 37 °C. Cells were maintained in low-PD 2i/LIF medium containing 20 nM JF646 HaloTag ligand (Promega, HT1060) [36], and Hoechst 33342 (Nacalai Tesque, 19172-51) was added prior to imaging. Time-lapse 3D stacks (11 planes at 0.80-µm spacing, two channels) were acquired every 120 s for 16 time points at 37 °C and 5% CO₂ on the widefield microscope described below.

### Microscopy

All images were acquired on a Leica THUNDER widefield microscope (DMi8 stand, AF 6000LX system; Leica Microsystems) equipped with a Hamamatsu ORCA-Fusion BT scientific complementary metal–oxide–semiconductor camera (C15440-20UP), an eight-channel light-emitting diode light source (CoolLED pE-800) and an HC PL APO 63×/1.40 oil-immersion objective, yielding an effective lateral pixel size of 103.6 nm across a 2,304 × 2,304-pixel field of view. Where indicated, Leica Instant Computational Clearing (ICC, version 9.5.0.19) was applied in LAS X (version 3.10.1.29575) immediately after acquisition using the adaptive strategy at strength 0.98.

Four image datasets were acquired on this system. Experiment 1 (Figs. 1–3 and Supplementary Fig. S2) comprised 30 non-overlapping fields across three wells (10 fields per well; 2,970 cells analysed), imaged over 21 z-planes at 0.40-µm spacing (nominal 399.5 nm) with excitation at 542 nm (A565, nascent RNA; 500 ms exposure), 470 nm (A488, mRNA; 400 ms) and 400 nm (DAPI; 50 ms). Experiment 2 (Figs. 1–3) was an independent sample imaged across a 2 × 2 tile grid with 10% overlap in a single well (387 cells analysed), over 21 z-planes at 0.40-µm spacing with excitation at 542, 470 and 400 nm (300, 300 and 50 ms exposures, respectively); two additional acquired channels (740 and 635 nm) were not analysed. Live-cell imaging of sgTelo–dCas9-HaloTag comprised five time-lapse movies acquired over 16 time points across 11 z-planes at 0.80-µm spacing in two channels (635 and 400 nm; Fig. 1b and Supplementary Fig. S1d). Finally, four fields of A647-labelled *Nanog* smFISH (26 z-planes at 0.40-µm spacing; excitation at 400, 470 and 635 nm) were acquired for single-stack timing benchmarks (Fig. 1b) and validation against the CPU implementation (Supplementary Fig. S1b).

### darksecGPU

darksecGPU (Python package darksec, version 1.1.0) follows the original Dark sectioning code [22]. Each plane is split by a Gaussian filter into a low-frequency part and the high-frequency remainder. The out-of-focus component of the low-frequency part is estimated with the dark-channel prior over a block set by the PSF [23], refined with a guided filter [37] and removed, and the high-frequency part is added back. As in the original code, the cut-off frequency of the Gaussian filter is derived from the emission wavelength, the numerical aperture (NA) and a fixed factor (1.83 cycles/µm for the 63×/1.40 objective at 520 nm). The moderate preset (two iterations, ω = 0.95, signal threshold 70 on the 0–255 working scale) reproduces the default of the original code; we call it the original setting. All arithmetic runs in float64 on the GPU through CuPy [38], because in float32 the variance term of the guided filter loses precision on 2,304 × 2,304 frames.

#### Linear setting

The linear setting (processing.profile: linear) differs from the original setting in two points. First, the estimated background is removed by subtraction instead of division. Second, before the background is estimated, a grey opening with a window of 21 pixels (four times the dark-channel window plus one) is applied to the low-frequency image to keep objects of spot size out of the estimate; the estimated background is then subtracted from the image before the opening. The other parameters are those of the moderate preset. The original setting remains the default, and its output is unchanged from version 1.0.0 (maximum difference 0). Unless stated otherwise, darksecGPU in this paper denotes the linear setting.

#### Calibration

For each dataset and channel, five planes and two time points are sampled from every file. The medians of their per-plane 0.1st and 99.9th percentiles define the floor and the ceiling of one linear map from raw counts to the working scale. The atmosphere statistics of each iteration are fixed in the same way, as medians of per-plane estimates refined in two fixed-point rounds. Every field, plane and time point then receives the same transform, and the output is returned in raw counts above the floor. A calibration is computed separately for each setting and can be saved and reused.

#### Implementation

Fast Fourier transform (FFT) sizes are padded to 13-smooth lengths with reflective padding (2,625 instead of 2,612 pixels for a 2,304-pixel frame). Each size is tested once with a forward–inverse round trip and processed with SciPy on the CPU [39] if the test fails, because cuFFT 10.3 returned wrong double-precision transforms intermittently for sizes with a prime factor of 373 or more (Supplementary Fig. S1c). darksecGPU reads Leica .lof files with their .xlif metadata as well as TIFF stacks, and writes ImageJ-compatible TIFF hyperstacks as uint16 (negative values clipped to zero) or float32. A command-line tool driven by one YAML file processes whole project folders. Detection and photometry used float32 output; the live movies were written as uint16. In a mode that reproduces the per-plane intensity scaling of the original code, the output of darksecGPU agreed with that of the original code (Supplementary Fig. S1a,b).

#### Linearity test

Gaussian spots (σxy 1.07 pixels, σz 1.04 planes) were added to raw A488 images at six brightness levels of 1, 2, 3, 5, 10 and 20 molecules, where one molecule was an amplitude of six times the noise σ of the raw image of the field (1,500 spots per field and level; one level per image; positions as described under Added spots). The added brightness was (raw + spots) − raw and the recovered brightness was darksecGPU(raw + spots) − darksecGPU(raw), both integrated over a disk of radius 3 pixels in planes z − 1 to z + 1; Fig. 1d shows the ratio of their medians. The slope was the least-squares slope of the log recovered against the log added brightness over the medians of the six levels. With the original setting, the slope was above 1 because the background estimate took in part of the spots themselves, and more so for dim spots. The opening window of the linear setting was chosen on four fields (three of Experiment 1 and one of Experiment 2). The setting was then evaluated on six other fields (one field per well of Experiment 1 and three fields of Experiment 2; Fig. 1d): the slopes were 1.016–1.037 (1.33–1.39 with the original setting), and the peak of SNR-4 spots was retained at 0.95–0.98 of its input value (0.54–0.72 with the original setting). No band artefacts were seen in any of the 34 fields of the two experiments.

#### Speed

GPU timings were measured on an NVIDIA GeForce RTX 4070 SUPER (12 GB) with CuPy 13.6 and cuFFT 10.9. The time for one stack is the computation alone with the input held in memory (median of three repeats, measured twice: 4.37 and 4.25 s). The time for one live movie is the time for reading the stacks and computing; for darksecGPU it is the sum over the 32 stacks (median of five movies, 121.9 s). CPU timings are those of an independent NumPy implementation of the original algorithm [40] on an Intel Core i7-14700F processor (20 logical processors under Windows Subsystem for Linux 2 (WSL2)), on one thread or on 20 single-threaded processes; they were measured with the original setting and were not repeated for the linear setting. For the live movie, the CPU implementation was run on one of the five movies (the movie of Supplementary Fig. S1d), on one thread (two runs, 1,872 and 1,951 s) and with one stack per process on 20 processes (median of three runs, 530 s). Thread pools were limited to one thread per process, processes were not pinned to cores, and no other heavy job was running.

### autoSpot3D

#### Segmentation and cell selection

Nuclei (DAPI) and cells (blurred A488 combined with DAPI) were segmented in 2D with Cellpose-SAM [41,42] on ICC images, and the same labels were used in every analysis. Cells with exactly one nucleus were kept, and cells touching the image border were excluded. Where adjacent fields overlapped, each cell was counted only in the field whose centre was closest to its nuclear centroid. Cells containing a pixel at 65,535 counts in any raw channel were excluded. The cell was the unit of analysis throughout.

#### Noise and spot shape

The noise σ of an image was estimated as 1.4826 times the median absolute deviation of the differences between x-neighbouring pixels (in large stacks, about four million evenly spaced differences), divided by √2; this estimate is insensitive to spots and smooth background. The noise σ of raw images was 67–109 counts in the 30 fields of Experiment 1 and 120–142 counts in the four fields of Experiment 2, and the out-of-focus background inside cells was 1,999–2,845 and 3,491–5,066 counts in the fields to which spots were added (three fields of Experiment 1, in which the noise σ was 82–109 counts, and the four fields of Experiment 2). The shape of single-mRNA spots was measured on raw images of six fields of Experiment 1, none of which was used for the evaluation with added spots, and of two of the four fields of Experiment 2. Isolated cytoplasmic detections of a model trained with Gaussian spots were used (0.7–1.4 single-molecule units, at least four planes from either end of the stack, no other detection within 1.0 µm; at most 3,000 per field; 7,464 and 2,624 spots). Each spot was located by fitting a Gaussian of fixed width (σxy 1.2 pixels, σz 1.05 planes) on a tilted plane, shifted to a common centre by cubic-spline interpolation and averaged in a window of ±4 planes and ±10 pixels. The average was re-centred on a fitted 3D Gaussian, the median of the border of each plane was subtracted, the window was tapered with a cosine between radii of 7 and 10 pixels, negative values were set to zero and the maximum was set to 1. Relative to the central plane, the centre pixel was 0.67 at −1 plane and 0.52 at +1 plane in Experiment 1 (0.66 and 0.55 in Experiment 2). SNR is the peak of a spot divided by the noise σ of the raw image of the field.

#### Simulation

Fields of 21 × 512 × 512 voxels (z, y, x) were simulated with one set of parameters per field. Each field imitated Experiment 1 or Experiment 2: its noise σ and out-of-focus background were drawn within ±30% of the values measured in the fields of that experiment to which spots were added (noise σ 57–160 counts; background inside cells 1,400–6,000 counts). The out-of-focus background had the shape of cells, with a ratio of outside to inside of 0.55–0.80. Spots were drawn with the measured spot shape of the imitated experiment, scaled by a factor of 0.74–1.26 in xy and 0.67–1.33 in z that was fixed for each field and varied by ±8% between spots, and placed at subvoxel positions by cubic-spline interpolation. The other parameters were: spot peaks of 1.5–8 times the noise σ, with a log-normal spread (CV 0.3) within the field; spots at least 0.15 µm apart; TS-like spots, 3–20 times brighter and 1.2–1.7 times wider in xy than a single spot and labelled as one spot; unlabelled dim structures larger than a spot (Gaussian, σxy 3–7 pixels, peak 0.5–2σ); a smooth background field; and Gaussian noise with correlation between neighbouring pixels, plus shot noise. From the same spots, background and noise, two images were made: a raw-like image, and a darksecGPU-like image obtained by processing the raw-like field with darksecGPU (linear setting) and the calibration of the imitated experiment. From each field, 49 blocks of 16 × 64 × 64 voxels were cut at the same positions in the two image types (7 × 7 grid inside a 32-pixel margin; z start drawn from 0–5). This gave 40,000 training blocks from 817 fields and 2,000 validation blocks from 41 fields. To imitate normalization over a whole field, the median of each block was shifted at random (by up to 15σ for raw-like blocks), and the noise σ used to normalize the block was multiplied by a random factor between 0.8 and 1.25. Spots can also be drawn as Gaussians of the measured widths, and ICC-like images simulated in place of darksecGPU-like images; these settings were used for the models of Supplementary Fig. S3.

#### Network and training

The centre of voxel i is at coordinate i. The prediction matrix has one grid cell per 4 × 4 pixels in xy and per plane in z; each cell holds a spot probability p and the offsets of the spot within the cell in z, y and x, each between 0 and 1 [13]. The network is a 3D U-Net [27,28] with two encoder levels; each block consists of two 3 × 3 × 3 convolutions with LeakyReLU activation (slope 0.2) followed by a squeeze-and-excitation module (reduction ratio 8) [29]. Pooling and upsampling act only in xy (factor 2); a second encoder reduces the full-resolution features to the grid, and a final 1 × 1 × 1 convolution with sigmoid activation outputs the four channels (32–128 filters per block, spatial dropout 0.2, 2.48 million parameters). The loss was the Dice loss on p [43] plus twice the root-mean-square error of the offsets in grid cells with a spot, as in deepBlink [13]. Training used Adam with AMSGrad [44,45], a learning rate of 3 × 10⁻⁴ (halved when the validation loss had not decreased for four epochs) and gradient clipping at norm 1.0, batches of 8 blocks, 40 epochs of 1,000 batches and random 90° rotations and flips in xy. The model with the lowest validation loss was kept; training took about 95 min on an NVIDIA RTX 4070 SUPER GPU with TensorFlow 2.19.0. Three models were trained once each with the same random seed: the model used in this paper, for which each block was raw-like or darksecGPU-like at random (20,054 and 19,946 blocks), and two models that saw only the raw-like or only the darksecGPU-like images of the same blocks. For Fig. 2d, a model trained in the same way but with Gaussian spots was used for comparison.

#### Inference

For each field, the median (on a subsampled grid of every second plane and every fourth pixel) and the noise σ (as described above) were computed once for the whole field, and the network input was (v − median)/(10σ), clipped to the range −5 to 20. Fields were processed in tiles of 256 × 256 pixels in xy that overlapped by 32 pixels, the outer 16 pixels of each tile being discarded, and all planes in z. Grid cells with p above 0.5 were converted to coordinates, and non-maximum suppression (NMS) kept only the most probable of detections within 1.5 planes in z and 2.5 pixels (0.26 µm) in xy. Detections in the first and last planes were discarded to avoid axial boundary artefacts and to allow intensity integration over planes z − 1 to z + 1. The tool warns when the voxel size differs from that of training (0.40 µm × 0.1036 µm) by more than 10%.

### Counting and bright spots

#### Integrated intensity, single-molecule unit and counting

The integrated intensity of a detection was the sum over a disk of radius 3 pixels in planes z − 1 to z + 1 around its rounded position, minus the number of summed pixels times the median of a ring 5–9 pixels from the centre in the same plane. It was measured on the raw image unless stated otherwise. For each field, the mode of the log10 integrated intensities of the cytoplasmic detections (inside the cell mask and outside the nuclear mask, positive intensity, cells without saturated pixels) was located on a Gaussian kernel density estimate (Scott’s bandwidth; evaluated between the 1st and 99th percentiles in steps of 0.002; at most 20,000 detections drawn at random). The single-molecule unit was 10 to the power of the mode. The s.d. was the median deviation from the mode of the values above the mode, divided by 0.6745. Detections with a log10 integrated intensity above the mode minus 2 s.d. were counted, each as one mRNA; no upper limit was applied. A bright spot that may contain several RNA molecules, such as a transcription site, was therefore counted once, and its brightness was reported separately in single-molecule units. The number of mRNAs per cell was the number of counted detections inside the cell mask, including those over the nuclear mask. In Experiments 1 and 2, the CV of the unit between fields was 4.1% and 3.8%, the threshold lay on average at 0.46 units (0.42–0.52 and 0.44–0.50 in single fields), and on average 75.0% and 75.6% of the detections inside cells of a field were counted.

#### Detection on raw and on darksecGPU images

For Supplementary Fig. S2b, spots were detected on the raw image or on the darksecGPU image of the same field. In both cases the integrated intensity was measured on the raw image, and the unit and the threshold obtained from the raw-input detections of the field were applied.

#### Bright spots and the intron channel

Detections of 2 units or more were grouped into 2–3, 3–5 and 5 or more units, over the nuclear mask or in the cytoplasm. The intron channel (A565) was analysed with the same model on raw images. Intron spots were A565 detections inside cells whose integrated intensity exceeded the 99th percentile of the cytoplasmic A565 detections of the field. After correction of the chromatic shift between the channels (Experiment 1: −0.05 planes, 0.38 and 0.30 pixels; Experiment 2: 0.01 planes, 0.32 and 0.33 pixels), exon-channel detections were matched to intron spots one to one within 0.4 µm in 3D, nearest pairs first. The control was the mean of four repetitions in which the intron coordinates were shifted by (17, −23), (−17, 23), (23, 17) and (−23, −17) pixels in xy. Confidence intervals are from 1,000 bootstrap resamples of cells.

#### Photometry on other images

For Supplementary Fig. S2e,f, the positions were those of the detections counted on raw images in the analysed cells, and only the image on which the integrated intensity was measured was changed: raw, darksecGPU with the linear setting, darksecGPU with the original setting, or ICC. On each image, the single-molecule unit was determined as above from the cytoplasmic detections measured on that image, and the brightness of a spot in units of that image was divided by its brightness in units of the raw image. In Supplementary Fig. S2e, medians were taken in bins of 0.1 in log10 brightness that contained at least 100 spots. ICC images are produced by the software of the instrument, whose processing is not documented in detail, and were not used for training.

### Evaluation of detection

#### Added spots

Spots with the measured shape were added to real images. For this purpose the shape was measured as described above on one field of each experiment that had not been used for the shape used in training; in Experiment 2, this field was also one of the fields to which spots were added. The peak was SNR times the noise σ of the raw A488 image of the field, measured before the spots were added (SNR 2, 3, 4, 6 and 8; the same counts for every input), the size was varied by ±8% between spots, and noise with a variance of four times the signal was added. The spots were placed inside cells, in planes 2–18, at least 0.6 µm from existing candidates and at least 1.2 µm from each other (1,500 spots per field and SNR). Three fields of Experiment 1 (one per well) and the four fields of Experiment 2 were used, with the same positions and random seeds for every detector and input. For darksecGPU input, the raw images with spots were processed with the linear setting. Detections in the image with spots that lay within 0.1 µm of a detection in the image without spots (one to one) were set aside; an added spot was recovered if one of the remaining detections lay within 0.4 µm of it (one to one). Detection rates were pooled over the fields of an experiment. In Experiment 2, two of the four fields had also been used to measure the spot shape used in training; in the other two fields, recall at SNR 4 was 0.914 for autoSpot3D and 0.862 for Spotiflow (0.919 and 0.857 in all four fields). No real image was used for training. Remaining detections with neither an added spot nor an earlier detection within 0.4 µm were counted as unmatched new detections; this number does not include spurious detections that were already present before the spots were added.

#### Bright added spots

For Fig. 2d, spots of the measured shape were scaled so that their integrated intensity was 1, 5, 10, 20 or 50 single-molecule units and were added to raw images of two fields (50 spots per brightness), with noise according to the measured relation between signal and variance. The number of detections within 1.0 µm in 3D of each added spot was counted for the model of this paper and for the model trained with Gaussian spots.

#### Comparison of training image types

For Fig. 2e, the models trained on raw-like images only, on darksecGPU-like images only, or on both were applied to raw and to darksecGPU input. Recall was measured with the added spots at SNR 4. For the counts per cell, the integrated intensity was measured on raw images, and the unit and the threshold of the model trained on both, with raw input, were applied to all models. Because each model was trained once, differences of 0.01–0.02 cannot be separated from variation between training runs.

#### Comparison methods

LoG detection used the LoG filter and the local-maximum detection of big-fish 0.6.2 [11] (voxel size 399.5 × 103.6 × 103.6 nm; spot radius 450 × 150 × 150 nm; minimum distance 1 × 2 × 2 voxels), followed by the same NMS and the same exclusion of the end planes as for autoSpot3D. The threshold was set for each image with the automated threshold of big-fish, also for each image with added spots; it was computed on the filtered stack before the end planes were excluded. It was 59–77 in the three fields of Fig. 2c. Over all raw fields, it was 56–84 in 24 of 34 fields; in the other 10 fields, all in Experiment 1, it was 292–333 and 153–245 detections per field remained. Spotiflow 0.6.5 [14] was fine-tuned from its pre-trained smfish_3d model for 8 epochs (batches of 8, learning rate 3 × 10⁻⁴) on the same 40,000 blocks with the same assignment of image types, so that the number of training batches was the same as for autoSpot3D; its validation loss changed by about 1% over the last three epochs (0.522, 0.523 and 0.518). Its probability threshold (0.42) maximized the F1 score at 0.4 µm on 300 validation blocks.

### Application to public data sets

#### Sequential RNA FISH (spinning-disk confocal)

Raw images were taken from a public data set (Zenodo, https://doi.org/10.5281/zenodo.10565509; CC BY 4.0) [7,30], acquired on a spinning-disk confocal microscope (voxel size 0.13 × 0.13 × 0.2 µm). They were processed with the published macros of that study (dark-image and flat-field correction, 3D drift correction, registration on the DAPI channel and splitting into rounds and channels), giving single-channel stacks of 12 combinations of RNA hybridization round and colour (11 rounds) in three fields (36 images). autospot3d measure was run on the 36 images (181 spots used; median σxy 0.99 pixels and σz 1.61 planes; noise σ 3.1–24.1 counts), and one model was trained with Gaussian spots and with raw-like and ICC-like images; the voxel size, the ranges of the spot widths and the ranges of noise and background were set to the measured values.

Detection used a probability threshold of 0.5 and the default NMS (2.5 pixels and 1.5 planes), without per-image tuning; two planes at each end of the stack were excluded. The spots of the original analysis were obtained by re-running the published big-fish pipeline of that study with its manually chosen threshold for each probe (8,118 spots). A brightness criterion was applied to both the autoSpot3D detections and the original spots. Brightness was the image smoothed with a Gaussian (σ = 1 pixel) minus the median of a ring 5–9 pixels from the centre in the same plane, divided by the noise σ, at the brightest smoothed voxel within ±1 voxel of the position; spots with a brightness of at least 20 were counted. Recall was the fraction of original spots (brightness at least 20; called T1 in Fig. 3) with a counted detection within 0.4 µm, and precision the fraction of counted detections with any original spot within 0.4 µm; the matching was not one to one. Images with fewer than 10 original spots of brightness at least 20 were excluded (9 of 36 images). The brightness criterion and the exclusion rule were chosen after initial results had been inspected. With all 36 images, recall was 0.990, precision 0.749 and the Spearman correlation of spot numbers 0.923. The model trained with Gaussian spots for our own microscope, applied after resampling the images to its voxel size, gave recall 0.982, precision 0.808 and Spearman ρ = 0.961 on the 27 images. The minimum distance between simulated spots was 1.45 pixels, as for our own data (0.19 µm for this data set and 0.09 µm for the yeast data set). The interval of the Spearman correlation is a 95% bootstrap interval over images (2,000 resamples).

#### Yeast smFISH (widefield)

Images and per-cell mRNA counts were taken from Li and Neuert [31] (Image Data Resource idr0047, https://doi.org/10.17867/10000118; CC BY 4.0): smFISH of *CTT1* (CY5) and *STL1* (TMR) in *Saccharomyces cerevisiae* before and 10 min after addition of NaCl, acquired on a widefield epifluorescence microscope with a 100× objective (pixel size 65 nm, z step 0.2 µm, 25 planes). We used four fields at 10 min and three fields at 0 min from three experiments, with the cell outlines published by the authors (87–485 cells per field). autospot3d measure was run on the 10-min stacks (1,428 spots used; median σxy 1.97 pixels and σz 1.43 planes), and one model was trained for both channels in the same way, with the measured voxel size, spot widths, noise and background; the range of spot peaks was set to 10.8–109.3 times the noise σ, estimated from the brighter component of the LoG maxima of the images. Detection used a probability threshold of 0.5. The NMS radii were set in physical length (0.26 µm in xy and 0.6 µm in z, the lengths that correspond to 2.5 pixels and 1.5 planes on our microscope; 4 pixels and 3 planes here). Counting used the mixture rule: a two-component Gaussian mixture was fitted to the log10 integrated intensities, the single-molecule unit was 10 to the power of the mean of the brighter component, and a detection was counted if its posterior probability for the brighter component exceeded 0.5 and its intensity exceeded the mean of the dim component, or if it contained at least 1.5 units. The mixture was fitted on the cytoplasmic detections of the 10-min fields of each experiment and channel and was also applied to the 0-min field of the same experiment, because fields with few mRNAs contain no single-molecule peak. These two settings were chosen after initial results on this data set had been inspected and were run with analysis scripts; they are available as options, off by default, in autoSpot3D 1.2.0. The number of mRNAs per cell is the number of counted detections inside the cell outlines divided by the number of cells in the field. The authors’ values are the means over all cells of the same experiment and time point in their tables (368–2,028 cells); the same cells could not be matched. The largest and the smallest ratio at 10 min both concerned *STL1*: 1.56 in one field of one experiment (90 cells; 18.4 versus 11.8 mRNAs per cell; 1.41 in the other field of that experiment) and 0.81 in the field of another experiment (176 cells; 15.3 versus 19.0). Because the authors’ values are means over all cells of an experiment and ours are means over single fields, part of these differences may reflect the cells sampled. Against the reference spots described under Development and evaluation, the F1 score was 0.78 for both genes with the model built for this data set, and 0.87 and 0.85 with the model trained with Gaussian spots for our own microscope, applied after resampling.

#### darksecGPU on the public images

darksecGPU 1.1.0 (linear setting, default parameters) was applied with the optical parameters of each data set; the numerical aperture of the yeast data, which is not given in the original report, was assumed to be 1.40 from the objective. It was applied to six of the 27 sequential FISH images (the 1st, 2nd, 13th, 14th, 26th and 27th when ranked by the number of spots of the original analysis) and to the yeast images (four fields at 10 min and three fields at 0 min, two channels). Detection and counting were then run on the processed images as described above, with the same models, which were not trained on processed images. The log–log slopes are those of the integrated intensities of detections matched one to one before and after processing.

### Automated analysis with a local LLM

#### Steps

The analysis followed six steps (Fig. 3a). (1) Four values were measured on the raw image: the median of the middle plane, the noise σ, the 5th percentile of the middle plane divided by its median, and the decrease of the per-plane median from the first to the last plane (linear fit), divided by twice the mean. (2) The LLM chose raw or darksecGPU (linear setting) input from the type of microscope (widefield or spinning-disk confocal), the optical parameters (pixel size, z step, NA and emission wavelength) and these four values; no image was given at this step. (3) Spots were detected with autoSpot3D (probability 0.5) in the chosen input image, and their integrated intensities were measured on the same image. (4) Three candidate thresholds were computed and the LLM chose one of them from a figure and the accompanying statistics. (5) Confirmation values were calculated: the fraction of detections counted, and the median integrated intensity divided by the noise σ for counted and for not-counted detections. (6) Spots above the chosen threshold were counted, and flagged images were left for manual review.

#### Candidate thresholds

The valley and the mixture threshold were computed on the log10 integrated intensities of the detections of one image, and the elbow threshold on a linear intensity axis. Valley: the brightest peak of the smoothed distribution, or a shoulder on its bright side, was taken as the single-molecule peak, and the threshold was the higher of the valley below this peak and the mode of the peak minus 2 s.d.; in 14 of the 16 images of Fig. 3c,e it was the mode minus 2 s.d. Mixture: a two-component Gaussian mixture in which the single-molecule component was shared between the images of the same experiment (own data), of the same experiment and channel including the 0-min images (yeast; for experiment 3, the 0-min image of experiment 2 was also included) or of the same round and colour (sequential FISH, three fields); the threshold was where the posterior probability of the single-molecule component was 0.5. Elbow: the number of detections at or above a threshold t was computed for 400 equally spaced values of t between the mode and the 99.9th percentile of the integrated intensities, and the threshold was the point of the curve of log10 number against t that lay furthest below the straight line joining its two ends, as in the automated threshold of big-fish [11].

#### Language model

An open-weight multimodal LLM (Qwen4-35B-A3B, 4-bit quantized GGUF file with its vision projector; Ollama model digest ed298dd1db69; obtained from https://huggingface.co/bartowski/Qwen4-35B-A3B-GGUF) was run with Ollama on the computer used for the analysis (NVIDIA GeForce RTX 4070 SUPER, 12 GB; the model file of 37 GB did not fit into the memory of the GPU, and the model ran partly on the CPU), with a context of 16,384 tokens, temperature 0, seed 1, reasoning enabled and output in JSON. For step 4, the LLM received one figure of 1,600 × 450 pixels (Fig. 3b) showing a 25-µm window of the maximum-intensity projection three times, each with circles on the spots counted at one candidate threshold, and the histogram of integrated intensities with the three thresholds, together with the counts and the fit statistics as text. It returned the chosen threshold, a flag and a reason. Each image was presented twice, with the candidates in the two opposite orders. An invalid answer was requested once more with another seed; if it was again invalid, the first available threshold in the order mixture, valley, elbow was used (at step 2, darksecGPU for widefield and raw for confocal images). When the two orders gave different choices, the choice of the first order was used. An image was flagged for manual review when the LLM set the flag for either order, when a repeated request or a default had been needed, when the two orders gave different choices, when no detection or more than 98% of the detections were counted, or when the median integrated intensity divided by the noise σ of the counted detections was less than twice that of the not-counted detections. One call took 6–25 s at step 2 and 20–204 s at step 4. The prompts are available from the corresponding author upon reasonable request.

#### Development and evaluation

The prompt, the layout of the figure and the rules above were fixed on six images (two fields of our data, two yeast images and two sequential FISH images). The evaluation images of Fig. 3c were not used for development; for the yeast *STL1* image of experiment 3, field 5, the *CTT1* channel of the same z-stack was one of the six development images. For our data, the count was compared with the count obtained with the counting rule of Supplementary Fig. S2 for the same cells (detections of autoSpot3D on raw images, cytoplasm). For yeast, the reference spots were those deposited with the TrueSpot study [46] (BioStudies S-BIAD1316): manual marks moved to the positions of computed candidates, which are therefore not independent of detection methods. Three stacks with reference spots (two channels each) were used; a fourth, in which the spots were 1.8 times wider along z, was not. Detections above the threshold inside the region of the reference spots were matched to them one to one, nearest first, within 4 pixels in xy and 2 planes in z. For these images, a model trained with the spot shape measured on these three stacks (858 spots) was used instead of the model of Supplementary Fig. S3. The maximum attainable F1 was the highest F1 over all thresholds: a threshold was placed at each distinct integrated intensity of the detections, the detections at or above it were counted, and F1 was computed with the same matching as for the candidate thresholds. In the images of Fig. 3c,e, all flags were raised by the LLM and none by the rules.

#### Models for each round and colour

For the sequential FISH images of Fig. 3d–f, the PSF was measured for each colour, and the brightness of single spots, the noise and the background were measured for each round and colour in fields 1 and 2, using the spots of the original analysis that were at least 20 times the noise σ above the local background. A model was then simulated and trained for each round and colour with the settings of the paper (raw-like images only) and applied to field 3. Step 2 was not run for these images and raw input was used. As for Supplementary Fig. S3, recall was the fraction of these spots with a counted detection within 0.4 µm, and precision the fraction of counted detections with any spot of the original analysis within 0.4 µm; the matching was not one to one, and the F1 score is the harmonic mean of the two values. Two of the eight rounds and colours (ND03_C1 and ND22_C2, field 3) were among the six development images, where they had been analysed with a single model for all rounds and colours. That model was trained on raw-like images only (Fig. 3d, left) and is not the model of Supplementary Fig. S3.

### Statistics

The cell was the unit of analysis. Detection rates are given with Wilson 95% confidence intervals [47], which refer to the pooled spots and not to the variation between fields. Correlations are Spearman’s ρ. The CV of the molecule unit is the standard deviation between fields divided by the mean; in Experiment 2 it rests on four fields. Fig. 2 and Supplementary Fig. S2 use the same table of detections on raw images. No hypothesis tests were performed.

### Software

All computations were run on one workstation (Intel Core i7-14700F, 128 GB of memory, NVIDIA GeForce RTX 4070 SUPER with 12 GB of memory; Windows 11 with Windows Subsystem for Linux 2 and Ubuntu 24.04, with 110 GB of memory available to Linux). Python 3.10.16 with CuPy 13.6.0 (nvidia-cufft-cu11 10.9.0.58) [38], NumPy 2.2.6 [40], SciPy 1.15.3 [39], scikit-image 0.25.2 [48], scikit-learn 1.7.1 [49], tifffile 2024.12.12, liffile 2025.4.12, cellpose 4.0.4 [41,42], big-fish 0.6.2 [11] and TensorFlow 2.19.0; Spotiflow 0.6.5 [14] with PyTorch 2.7.1+cu126. Images were processed with development copies of darksec 1.1.0 and of autoSpot3D and with analysis scripts.

## Acknowledgements

We thank Ruijie Cao and Peng Xi (Peking University) for making the Dark sectioning code and its reference data public and for correspondence, Ruri Ohishi and Masami Tsukahara for experimental support, and all members of the laboratory.

## Funding

This work was supported by The Japan Society for the Promotion of Science (JSPS) KAKENHI grant to Hiroaki Ohishi [JP25K02255]; The Japan Science and Technology Agency (JST), PRESTO grant to Hiroaki Ohishi [JPMJPR24O3]; The Nakatani Foundation and Astellas Foundation for Research on Metabolic Disorders to Hiroaki Ohishi. The funders had no role in study design, data collection and analysis, decision to publish, or preparation of the manuscript.

## Author contributions

H.O. conceived and designed the study, performed the experiments and imaging, developed the software, analysed the data and wrote the manuscript. Y.I. contributed to GPU-based image analysis and to setting up the microscope for RNA smFISH. S.H. contributed to discussions on samples. H.K. reviewed and edited the manuscript.

## Competing interests

The authors declare no competing interests.

## Use of AI tools

The software, the analysis scripts and this manuscript were developed with the help of large language models (Claude, Anthropic; Gemini, Google; ChatGPT, OpenAI) for code, analyses and drafting. The authors checked the code, every number against the analysis output, and the text, and take full responsibility for the content.

## Supplementary Figures

**Supplementary Figure S1.**
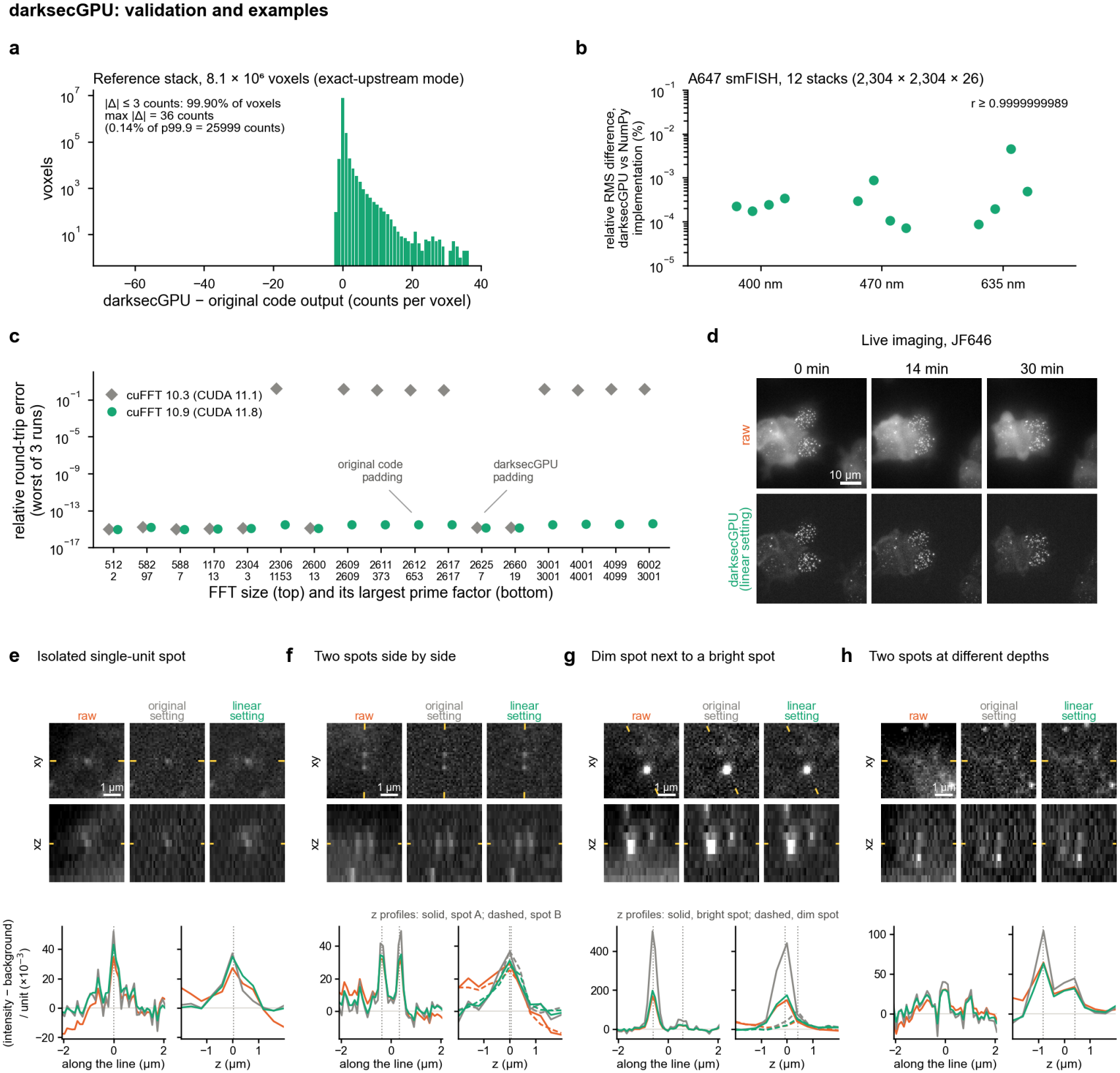
darksecGPU: validation and examples. (a) Voxel-wise difference between darksecGPU in exact-upstream mode and the output shipped with the original code for its reference input (512 × 512 × 31 voxels, uint16). (b) Relative root-mean-square difference between darksecGPU in exact-upstream mode and a NumPy implementation of the original code on 12 stacks of the A647 smFISH dataset (four fields × 400, 470 and 635 nm; 2,304 × 2,304 × 26). (c) Relative error of a forward–inverse two-dimensional double-precision FFT (worst of three runs) for 17 sizes, with cuFFT 10.3 (CUDA 11.1) and cuFFT 10.9 (CUDA 11.8). An error near 1 means a wrong result. cuFFT 10.3 failed intermittently for every size with a prime factor of 373 or more, including the 2,612-pixel padding that the original code uses for 2,304-pixel frames; darksecGPU pads to 13-smooth sizes (2,625 pixels) and tests each size before use. (d) Live imaging of telomeres (sgTelo–dCas9-HaloTag, JF646): raw and darksecGPU (linear setting) at three time points; maximum-intensity projections of 11 planes, one display range per row. Scale bar, 10 µm. (e–h) The same spots in the raw image and after darksecGPU with the original and the linear setting (Experiment 1, A488): an isolated spot of about one single-molecule unit (e), two spots side by side (f), a dim spot next to a bright spot in the nucleus (g) and two spots at nearly the same xy position at different depths (h). Top, one plane (4.2 µm wide); middle, xz section along the line marked in yellow (11 planes); bottom, intensity along the line and along z after subtraction of the local background and division by the single-molecule unit of the field in the same image. Scenes were chosen by rule among detections in the upper quartile of the signal-to-noise ratio and are not representative of dim spots. Scale bars, 1 µm.

**Supplementary Figure S2.**
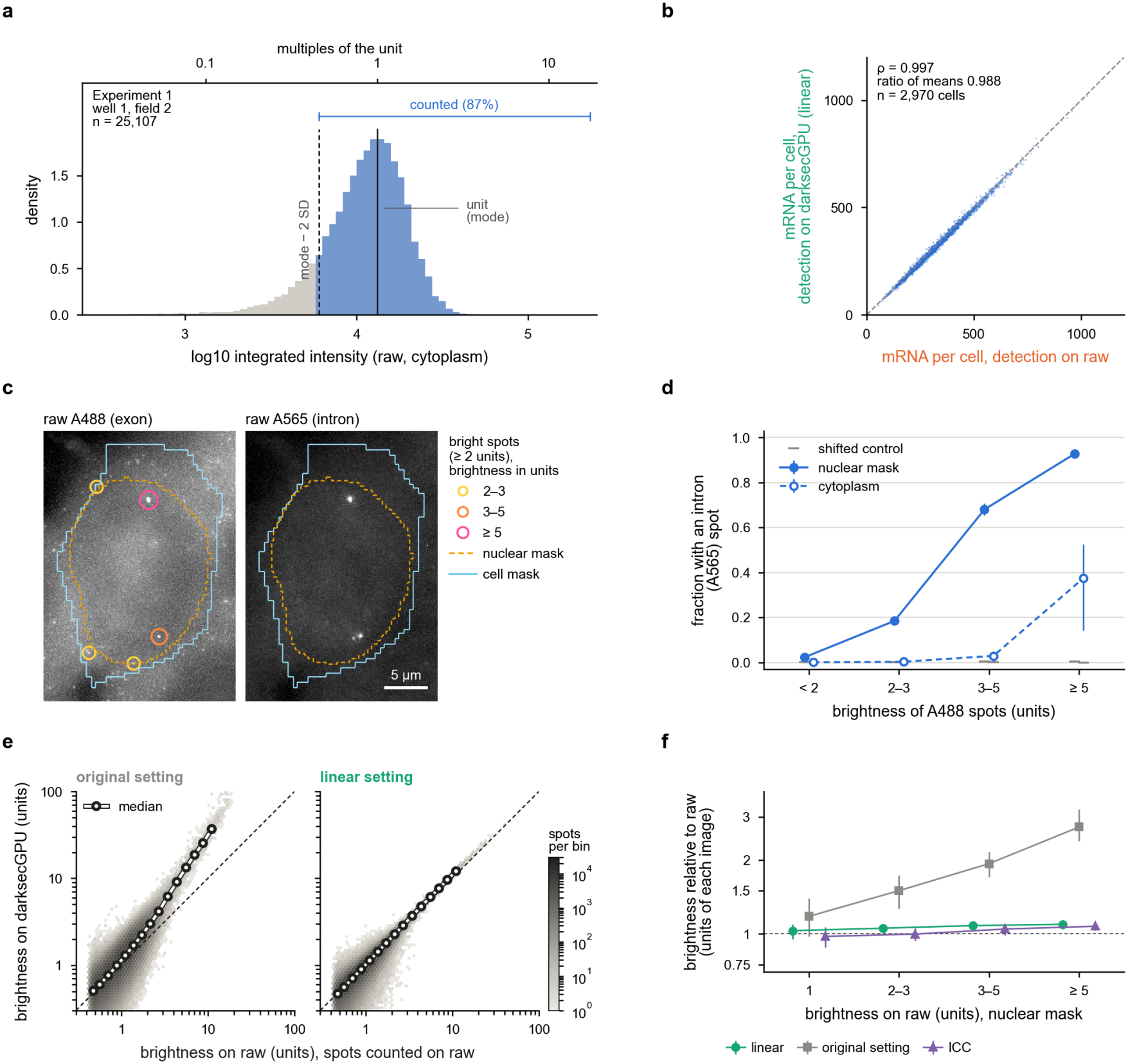
Counting mRNA by brightness and reading bright spots. (a) Integrated intensity of cytoplasmic detections in one field (raw image, Experiment 1; n = 25,107). Solid line, mode of the distribution, taken as the unit; dashed line, mode − 2 s.d. Detections brighter than this threshold are counted (blue; 87% of the cytoplasmic detections in this field). Top axis, brightness in multiples of the unit. (b) mRNA per cell when spots were detected on the raw image or on the darksecGPU (linear) image (2,970 cells, Experiment 1). In both cases brightness was measured on the raw image and the same unit and counting threshold were applied, so that only the image used for detection differs. ρ, Spearman correlation; ratio of means, darksecGPU input divided by raw input; dashed line, equal counts. (c) Example cell. Left, raw exon channel (A488) with detections of ≥ 2 units ("bright spots") marked by brightness class, over the nuclear mask and in the cytoplasm; right, raw intron channel (A565) of the same region. Maximum projections; solid outline, cell mask; dashed outline, nuclear mask. Scale bar, 5 µm. (d) Fraction of exon-channel spots that coincide with an intron-channel spot (within 0.4 µm, one-to-one), by brightness class, over the nuclear mask and in the cytoplasm. Error bars, 95% confidence intervals (bootstrap over cells); grey marks, control with shifted positions. (e) Brightness of the same spots measured on raw and, at the same positions, on darksecGPU images made with the original or the linear setting, in units of each image (9.9 × 10⁵ spots counted on raw). Grey scale, number of spots per bin (logarithmic); line with circles, median per brightness bin; dashed line, y = x. With the original setting the median ratio to raw rose with brightness (1.11 at 0.9 units, 1.78 at 3.5 units, 3.3 at 11 units); with the linear setting it stayed close to 1 (1.01, 1.07 and 1.09). (f) Brightness relative to raw for spots over the nuclear mask, grouped by their brightness on raw and measured on darksecGPU (linear), darksecGPU with the original setting, and ICC images. Points, medians; bars, interquartile range. All data, Experiment 1.

**Supplementary Figure S3.**
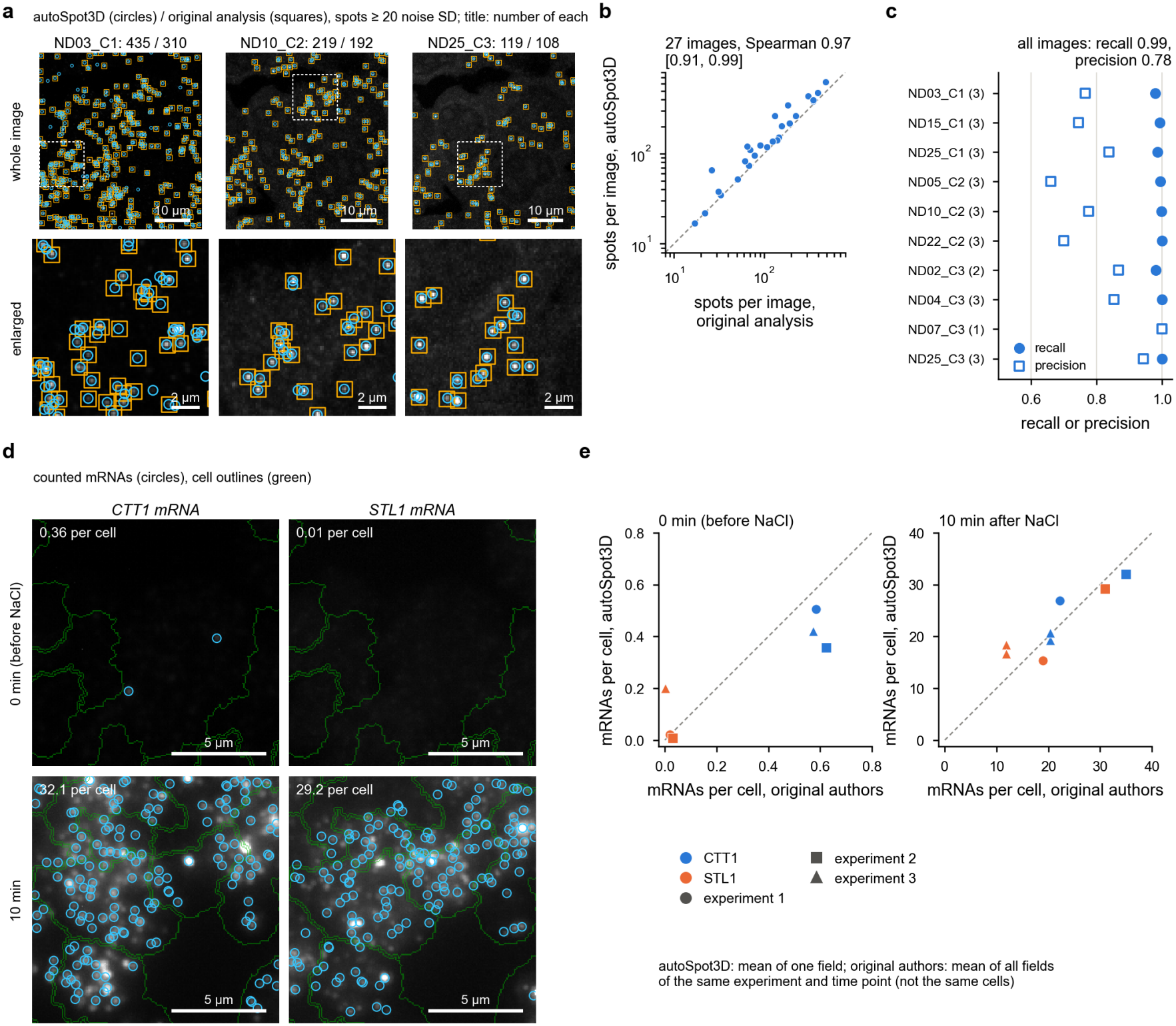
Application to public data sets from other microscopes. For each data set, a model was built from the images with autospot3d measure, simulate and train, and was applied without per-image tuning. (a–c) Sequential RNA FISH on a spinning-disk confocal microscope [7,30] (voxel 0.13 × 0.13 × 0.2 µm; 12 combinations of round and colour × 3 fields). autoSpot3D detections were compared with the spots of the original analysis (big-fish with a manually chosen threshold for each probe); in both, spots at least 20 times the noise σ above the local background were counted. (a) Three images from different rounds (maximum-intensity projections) with autoSpot3D detections (circles) and spots of the original analysis (squares). Numbers, autoSpot3D / original analysis. Top, whole image; bottom, enlargement of the dashed square. Scale bars, 10 µm (top) and 2 µm (bottom). (b) Number of spots per image, autoSpot3D against the original analysis (27 images with at least 10 spots in the original analysis; Spearman ρ = 0.97, 95% bootstrap interval 0.91–0.99). Dashed line, y = x. (c) Recall (filled circles) and precision (open squares) for each round and colour (number of images in parentheses; matching distance 0.4 µm). All 27 images: recall 0.99, precision 0.78. (d,e) smFISH of *CTT1* and *STL1* in budding yeast before and 10 min after addition of NaCl, on a widefield microscope [31] (voxel 0.065 × 0.065 × 0.2 µm). For this data set, the NMS radii were set in physical length and the single-molecule unit was fitted on the 10-min fields of each experiment (Methods). (d) One experiment before (top) and 10 min after (bottom) NaCl, with the detections counted as mRNAs (circles) and the cell outlines of the original authors (green). Maximum-intensity projections of five planes; the same display range for both time points. Numbers, mean mRNAs per cell in the field. Scale bars, 5 µm. (e) Mean number of mRNAs per cell, autoSpot3D against the values of the original authors, before (left) and 10 min after (right) NaCl. Each point is one field (autoSpot3D) against the mean of all cells of the same experiment and time point in the authors’ tables; the cells are not the same. Colours, genes; symbols, experiments. Dashed line, y = x.

## Notes

### Competing Interest Statement

The authors have declared no competing interest.

